# Type IX collagen regulates actinotrichia dynamics and organization during zebrafish fin growth

**DOI:** 10.64898/2026.12.13.773746

**Authors:** Jin Hagiwara, Hiromu Hino, Hibiki Nakagawa, Shigeru Kondo, Junpei Kuroda

## Abstract

Actinotrichia are fibrous collagen structures that support fin morphogenesis in teleosts and undergo continuous rearrangement as the fin grows. However, it remains unclear how pre-existing actinotrichia are maintained at the growing fin tip during fin elongation. Here, we investigated the role of Col9a1c, a type IX collagen α1 chain associated with actinotrichia, in the actinotrichia maintenance and rearrangement during zebrafish caudal fin growth. Pulse-chase labeling revealed that pre-existing actinotrichia maintained and progressively repositioned toward the distal fin tip in wild-type fish. In contrast, in *col9a1c* mutants TRAP-positive cells accumulated abnormally around pre-existing actinotrichia, which were rapidly eliminated and replaced by newly formed actinotrichia. Genetic suppression of TRAP-positive cells partially rescued the loss of pre-existing actinotrichia in *col9a1c* mutants. However, the remaining actinotrichia failed to undergo normal distal repositioning during fin growth. In addition, *col9a1c* mutants exhibited abnormal actinotrichia morphology, disrupted paxillin localization in adjacent mesenchymal cells, and reduced contacts between mesenchymal cells and actinotrichia. These results indicate that Col9a1c supports the maintenance and distal repositioning of pre-existing actinotrichia during fin growth by preserving actinotrichia organization and facilitating interactions with mesenchymal cells.

## Introduction

The extracellular matrix (ECM) plays essential roles in shaping tissues and establishing their mechanical properties during vertebrate development (Frantz et al., 2010; Walma and Yamada, 2020). Among its components, collagen fibers form highly organized structures characteristic of individual tissues and contribute to their specific functions (Benninghoff, 1925; Cassidy et al., 1989; Hulmes, 2002; Kalson et al., 2015; Kashimoto et al., 2022; Ottani et al., 2001). Although these collagenous structures can persist throughout periods of substantial tissue growth, how their organization is maintained within enlarging tissues remains poorly understood. A unique opportunity to address this question is provided by actinotrichia, collagenous fiber bundles located in the distal region of teleost fins (Becerra et al., 1983; Marí-Beffa and Murciano, 2010). Because actinotrichia are regularly arranged beneath the epidermis and can be visualized individually *in vivo*, they provide an attractive model for investigating how collagen fiber structures are maintained and reorganized during tissue growth. During fin development and regeneration, actinotrichia are formed before the appearance of bony fin rays (König et al., 2018; Zhang et al., 2010), and defects in their formation cause severe abnormalities in fin morphogenesis, indicating that they play important roles in shaping the developing fin (Durán et al., 2011; Hanzelova et al., 2026; Huang et al., 2009; Nakagawa et al., 2022; Tanimoto et al., 2026; Zhang et al., 2010).

Recent advances in live imaging techniques have enabled detailed analyses of actinotrichia dynamics during fin growth. Our previous study demonstrated that pre-existing actinotrichia are progressively shifted toward the distal fin tip while new actinotrichia are continuously added between existing fibers (Kuroda et al., 2024). Individual actinotrichia undergo distal translocation and elongation, whereas a subset of actinotrichia is site-specific degraded by TRAP-positive cells. Together, these findings indicate that actinotrichia are not static supporting structures but highly dynamic collagenous fibers that continuously undergo formation, translocation, and degradation during fin growth. However, how pre-existing actinotrichia are maintained at the growing fin tip and how their characteristic radial arrangement is preserved over time remain unknown.

Actinotrichia are composed of multiple extracellular matrix proteins, including type I collagen (Durán et al., 2011), type II collagen (Durán et al., 2011; Lalonde and Akimenko, 2018), type IX collagen (Nakagawa et al., 2023), and Actinodin proteins (Zhang et al., 2010). Among these components, Col9a1c, an α1 chain of type IX collagen, localizes to actinotrichia and is required for their normal organization. Type IX collagen belongs to the family of fibril-associated collagens with interrupted triple helices (FACIT collagens) (Shaw and Olsen, 1991). In mammalian cartilage, it forms covalent cross-links with type II collagen (Eyre et al., 1987; Eyre et al., 2004; Wu et al., 1992) and is thought to contribute to the higher-order organization of collagen fibrils and the maintenance of the cartilage matrix (Luo et al., 2017). In zebrafish, loss of *col9a1c* causes progressive disorganization of actinotrichia and abnormalities in fin-ray morphology, despite the initial formation of actinotrichia (Nakagawa et al., 2022). Notably, despite being an extracellular matrix component of actinotrichia, Col9a1c influences not only actinotrichia organization but also fin-ray morphogenesis and overall fin shape. These observations suggest that Col9a1c may play roles beyond simply serving as a structural component of the actinotrichia matrix, potentially influencing the organization of actinotrichia and their interactions with surrounding cells. However, how Col9a1c contributes to actinotrichia organization and fin morphogenesis remains unknown.

Previous work showed that fin mesenchymal cells (MCs) extend processes along actinotrichia and may contribute to their alignment (Kuroda et al., 2020), whereas TRAP-positive cells selectively remove a subset of actinotrichia during fin growth (Kuroda et al., 2024). These observations suggest that interactions between actinotrichia and surrounding cells may play important roles in maintaining the organization of pre-existing actinotrichia during fin growth. However, the molecular and cellular mechanisms underlying these processes remain poorly understood. In this study, we investigated how pre-existing actinotrichia are maintained during fin growth and the role of Col9a1c in this process. Using pulse-chase labeling, genetic suppression of TRAP-positive cells, electron microscopy, and analyses of MCs-actinotrichia interactions, we show that Col9a1c is required for maintaining pre-existing actinotrichia at the growing fin tip. Loss of Col9a1c enhances TRAP-positive-cell-mediated removal of pre-existing actinotrichia and impairs interactions between actinotrichia and MCs. These findings suggest that Col9a1c supports fin morphogenesis by promoting the maintenance and redistribution of pre-existing actinotrichia through interactions with surrounding cells. This study provides new insight into how extracellular matrix components support tissue morphogenesis through the coordinated regulation of collagen fiber dynamics and cell–matrix interactions.

## Result

### *col9a1c* mutants exhibit impaired maintenance of pre-existing actinotrichia during fin growth

We have previously reported that in *col9a1c* mutants, abnormalities in the size and orientation of actinotrichia become apparent during juvenile fin growth (Nakagawa et al., 2022) (Fig. 1A). To determine whether these abnormalities are accompanied by changes in actinotrichia dynamics, we focused on the fate of pre-existing actinotrichia during fin growth. In wild-type fins, pulse-chase labeling with Diaminofluorescein-FM (hereafter referred to as DAF) showed that pre-existing actinotrichia shift distally as the fin grows and remain at the fin tip (Kuroda et al., 2024). We therefore asked whether pre-existing actinotrichia are similarly maintained at the growing fin tip in *col9a1c* mutants. To address this question, we performed pulse-chase labeling in juvenile zebrafish using Diaminorhodamine-4M (hereafter referred to as DAR). To visualize actinotrichia, we used a transgenic line expressing And1-GFP, which labels actinotrichia by GFP fluorescence (Kuroda et al., 2020). Pre-existing collagen fibers were pulse-labeled with DAR and the same distal fin region was repeatedly imaged immediately after labeling (0 days post-labeling; 0 dpl) and again at 2 and 4 dpl (Fig. 1B). In wild-type fish, the pre-existing actinotrichia labeled with DAR at 0 dpl remained at the fin tips at all three time points (0, 2 and 4 dpl). Consistent with previous reports (Kuroda et al., 2024), these actinotrichia gradually shifted distally relative to the same fin-ray segment as the fin grew (Fig. 1C). In contrast, in *col9a1c* mutants, the DAR-labeled actinotrichia decreased progressively from 0 to 4 dpl and had almost completely disappeared by 4 dpl (Fig. 1D). Notably, the fin tips themselves continued to extend distally relative to the same bony segments, indicating that the fin tissue continued to grow even though the pre-existing actinotrichia disappeared within a short period of time.

**Figure 1.**
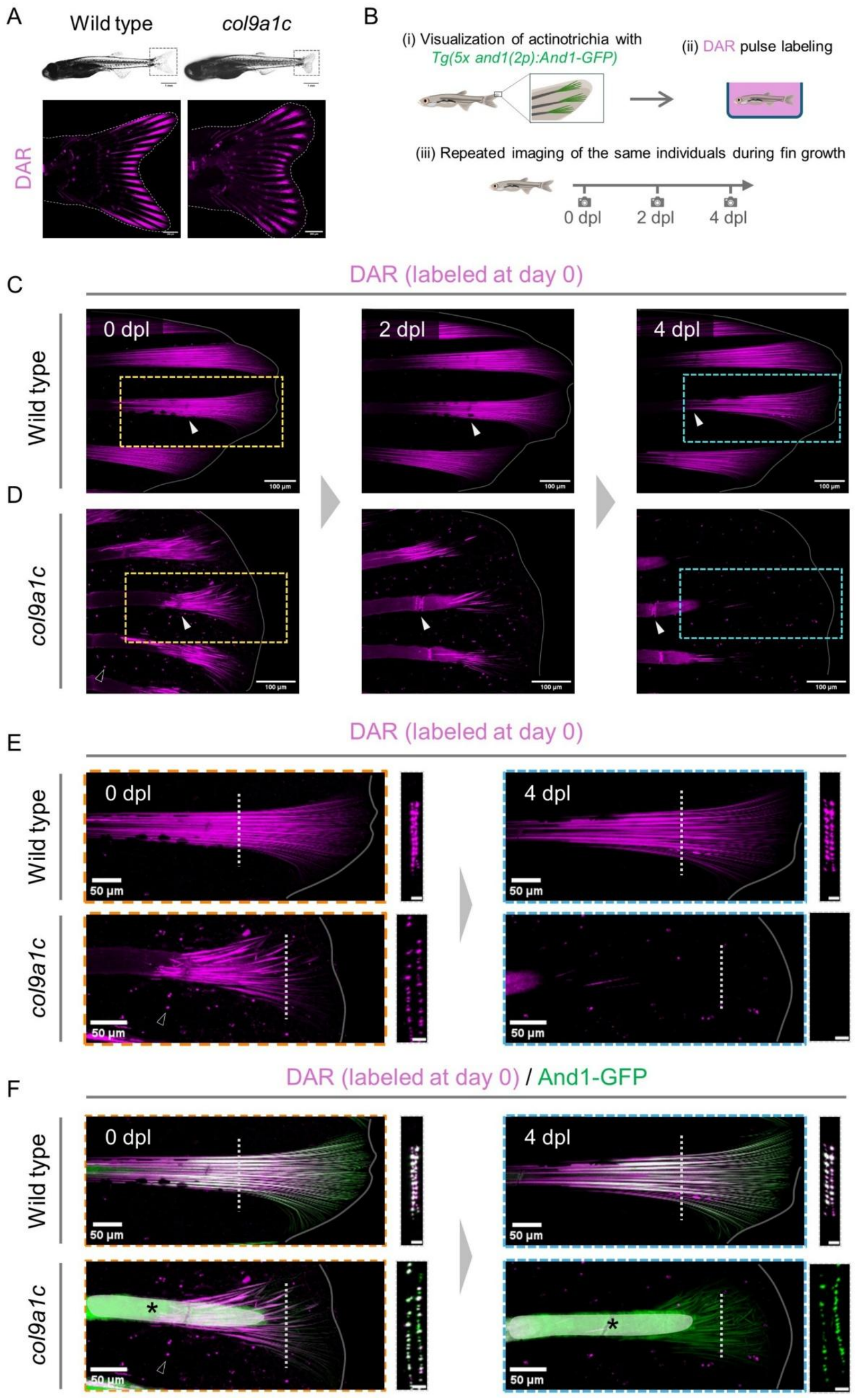
Pre-existing actinotrichia are rapidly replaced by newly formed actinotrichia in *col9a1c* mutants. (A) Upper row: Representative bright-field images showing the overall morphology of wild-type and *col9a1c* mutant zebrafish at the developmental stage used for the analysis. Lower row: Representative confocal images of the caudal fin regions of wild-type and *col9a1c* mutant zebrafish at 3 weeks post-fertilization (wpf). Collagenous structures were fluorescently labeled with DAR (magenta) by whole-mount staining. White dashed lines indicate the fin outlines. Scale bars: 1 mm (upper row) and 200 μm (lower row). (B) Schematic workflow for DAR-based pulse-chase analysis in juvenile And1-GFP transgenic zebrafish. dpl, days post-labeling. (C–F) Temporal changes in DAR-labeled actinotrichia tracked in individual And1-GFP transgenic zebrafish. (C, D) Confocal MIP images of DAR-labeled actinotrichia in wild-type (C) and *col9a1c* mutant (D) individuals at 0, 2, and 4 dpl. White arrowheads indicate the corresponding bone segment positions across time points. Yellow and blue dashed boxes indicate the areas shown at higher magnification in the left and right columns of E and F, respectively. Scale bars: 100 μm. (E, F) Magnified confocal MIP images of DAR-labeled actinotrichia (E, magenta) and merged DAR (magenta) and And1-GFP (green) signals (F) at 0 dpl (left column) and 4 dpl (right column), together with corresponding transverse optical sections. The upper rows show the wild type, and the lower rows show the *col9a1c* mutant. Gray lines indicate the fin outlines; white dashed lines indicate the positions of the transverse optical sections; black arrowheads indicate nonspecific DAR signals; black asterisks indicate the fin-ray bones. Scale bars: 50 μm (MIP images) and 10 μm (transverse optical sections).

We next asked whether new actinotrichia were formed as pre-existing actinotrichia disappeared in *col9a1c* mutants. To address this question, DAR and And1-GFP signals were compared at the distal tip of the third fin ray from the dorsal side in wild-type fish and *col9a1c* mutants at 0 and 4 dpl. At 0 dpl, DAR-labeled actinotrichia were distributed at the fin tips in both wild-type fish and *col9a1c* mutants (Fig. 1E, left). DAR and And1-GFP signals largely overlapped in both genotypes, indicating that the same actinotrichia were visualized by the two markers (Fig. 1F, left). Cross-sectional images also confirmed the colocalization of DAR and And1-GFP signals. In wild-type fish, pre-existing actinotrichia remained at the fin tips at 4 dpl, and the DAR and And1-GFP signals continued to overlap (Fig. 1E, F, right, wild type). In contrast, DAR-labeled actinotrichia were almost completely absent in *col9a1c* mutants at 4 dpl (Fig. 1E, right, *col9a1c* mutants). Nevertheless, abundant And1-GFP-positive actinotrichia were present at the fin tip, indicating that new actinotrichia had formed (Fig. 1F, right, *col9a1c* mutants). Consistent with these observations, cross-sectional images revealed And1-GFP-positive actinotrichia with little or no detectable DAR signal. Together, these results demonstrate that although actinotrichia themselves remain present at the fin tips in *col9a1c* mutants, the pre-existing actinotrichia are rapidly lost and replaced by newly formed actinotrichia. Thus, in addition to the previously reported defects in actinotrichia size and orientation, *col9a1c* mutants exhibit impaired maintenance of pre-existing actinotrichia during fin growth.

### Disrupted actinotrichia ultrastructure and associated putative actinotrichia-degrading cells in *col9a1c* mutants

As shown in Fig. 1, the maintenance of pre-existing actinotrichia at the growing fin tip was impaired in *col9a1c* mutants. EGFP-tagged Col9a1c has previously been shown to localize specifically to actinotrichia (Nakagawa et al., 2023). Therefore, loss of Col9a1c could alter both the structure of actinotrichia and their interface with surrounding cells. To identify structural or cellular changes that might contribute to the loss of pre-existing actinotrichia from the fin tip, we examined wild-type and *col9a1c* mutant fins by transmission electron microscopy (TEM). In the distal region of wild-type fins, actinotrichia were aligned within the mesenchyme along the inner surface of the hemirays (Fig. 2A, A’). In transverse sections, actinotrichia displayed circular or oval profiles with smooth outlines. Putative MCs were in direct contact with actinotrichia surfaces (Fig. 2A’’). In *col9a1c* mutant fins, most actinotrichia exhibited irregular cross-sectional profiles, and some had clefts extending inward from the surface (Fig. 2B, B′). Huang and colleagues reported that some actinotrichia appeared broken in *prp* mutants (Huang et al., 2009), which carry a missense mutation in *col9a1c*. In the *col9a1c* mutant fins examined here, large cells surrounded some of the abnormal actinotrichia (blue-shaded cells in Fig. 2B′). These large cells differed in morphology from the MCs in direct contact with actinotrichia in wild-type fins. Some of their processes extended into clefts in the actinotrichia (blue arrow in Fig. 2B″). At some sites, gaps were visible between the large cells and the actinotrichia they surrounded (Fig. 2B″). Within some of these cells, we also observed structures resembling the crystalline matrix of actinotrichia. These morphological features raise the possibility that the large cells contribute to actinotrichia degradation. Thus, TEM analysis revealed two features of *col9a1c* mutant fins: abnormal actinotrichia ultrastructure and the presence of large, putative actinotrichia-degrading cells.

**Figure 2.**
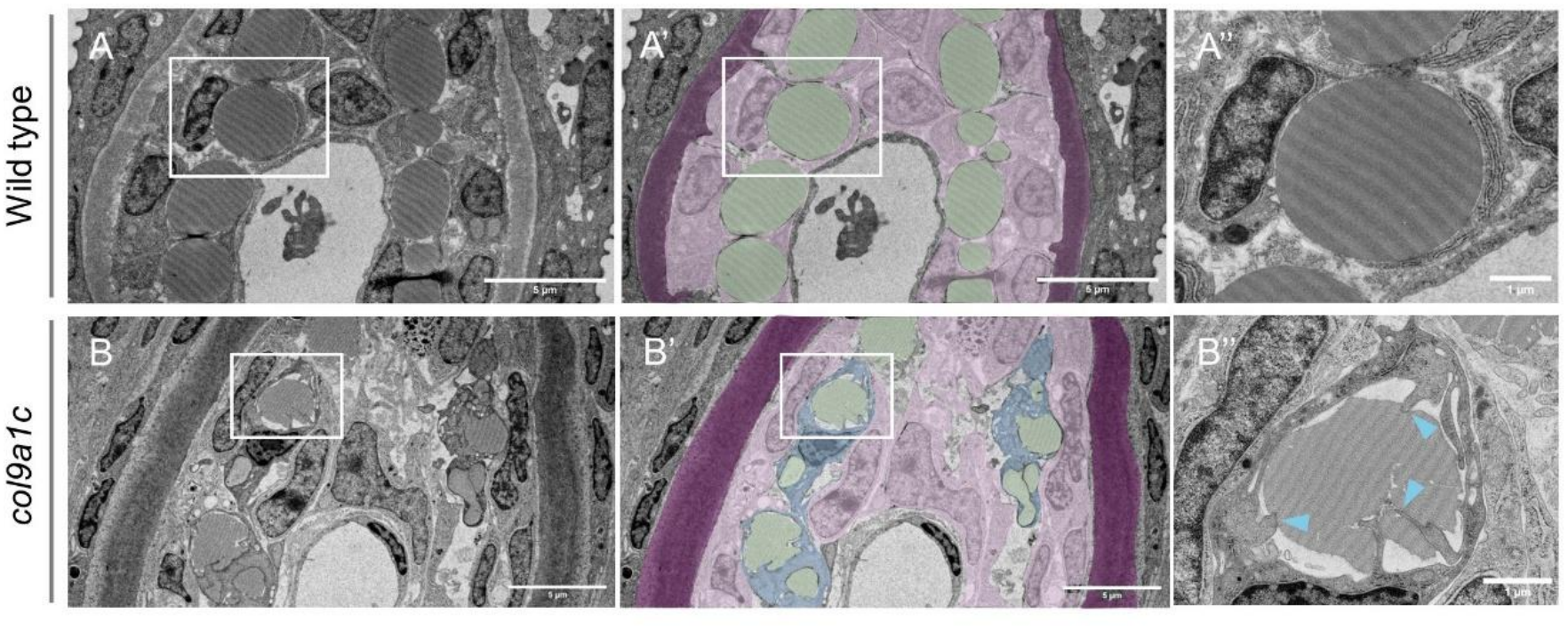
Ultrastructural abnormalities of actinotrichia and their association with putative actinotrichia-degrading cells in *col9a1c* mutants. (A–B’’) TEM analysis of the caudal fin tip region in wild-type (A–A’’) and *col9a1c* mutant (B–B’’) zebrafish at 1 month post-fertilization (mpf). (A, B) Transverse sections of the caudal fin tips of wild-type (A) and *col9a1c* mutant (B) zebrafish. (A’, B’) False-colored TEM images highlighting hemirays (dark purple), actinotrichia (green), surrounding cells, including mesenchymal cells and osteoblasts (light purple), and putative actinotrichia-degrading cells (light blue). White boxes indicate the areas shown at higher magnification in A’’ and B’’. Blue arrowheads indicate cellular protrusions of putative actinotrichia-degrading cells. Scale bars: 5 μm (A, A’, B, B’) and 1 μm (A’’, B’’).

### Reducing TRAP-positive cell abundance expands the actinotrichia distribution area in *col9a1c* mutants

The TEM analysis in Fig. 2 revealed the presence of multiple putative actinotrichia-degrading cells with distinctive ultrastructural features in *col9a1c* mutants. These observations suggested that cell-mediated removal may contribute to the rapid disappearance of pre-existing actinotrichia. We recently reported that TRAP-positive cells distributed in the distal fin region play a central role in actinotrichia degradation (Kuroda et al., 2024). We therefore used a TRAP transgenic reporter line to examine whether the distribution and abundance of TRAP-positive cells differed between wild-type and *col9a1c* mutant fins. In this line, Lifeact-GFP visualizes cell morphology, whereas H2B-RFP labels nuclei. In wild-type fins, TRAP-positive cells were sparsely distributed in the distal region (Fig. 3A). These cells displayed an elongated morphology consistent with that previously reported (magnified view in Fig. 3A). In contrast, TRAP-positive cells were markedly more abundant and densely concentrated in the region containing actinotrichia in *col9a1c* mutant fins. These cells extended protrusions along the proximodistal axis (magnified view in Fig. 3B). We next performed *ex vivo* live imaging of cultured fin tissues from *col9a1c* mutants to examine whether TRAP-positive cells directly participate in actinotrichia degradation (Fig. S1). TRAP-positive cells were observed contacting actinotrichia and extending protrusions along them, while the contacted actinotrichia gradually fragmented and disappeared. These results indicate that TRAP-positive cells accumulate abnormally in the distal fin region of *col9a1c* mutants and directly contribute to actinotrichia degradation.

**Figure 3.**
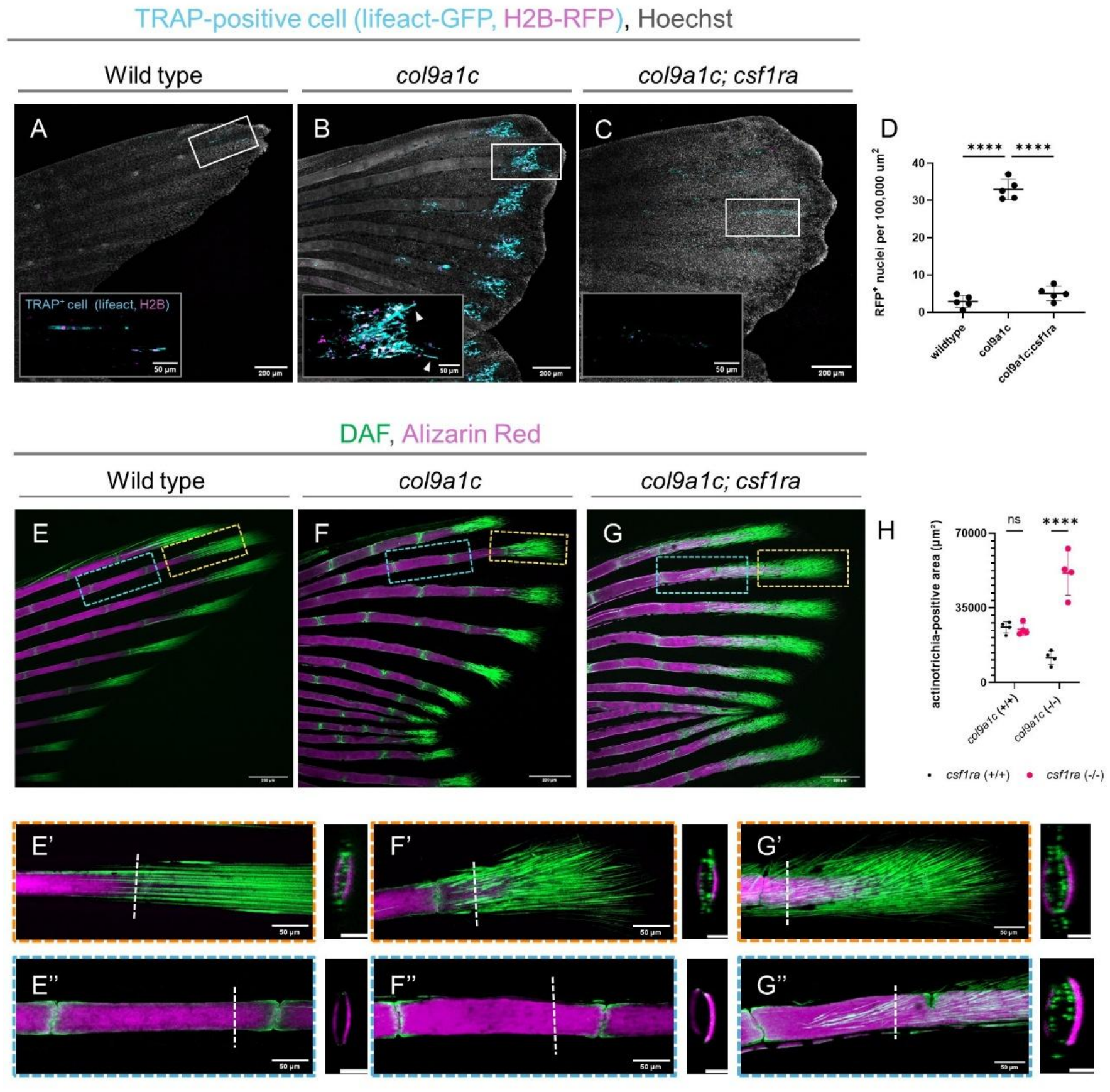
TRAP-positive cells accumulate in *col9a1c* mutants, and their suppression expands the actinotrichia distribution. (A–C) Representative confocal MIP images of the caudal fin tip of Tg (TRAP: Lifeact-GFP: ires: H2B-RFP) zebrafish in wild-type (A), *col9a1c* mutant (B) and *col9a1c; csf1ra* double-mutant (C) backgrounds. TRAP-positive cells are visualized by Lifeact-GFP (cyan) and H2B-RFP (magenta), and nuclei are counterstained with Hoechst (gray). White boxes indicate the areas shown at higher magnification in the insets at the lower left of each panel. White arrowheads indicate pseudopodia extending from TRAP-positive cells. Scale bars: 200 μm (A–C) and 50 μm (insets). (D) Density of H2B-RFP-positive nuclei in Tg (TRAP: Lifeact-GFP: ires: H2B-RFP) zebrafish in wild-type, *col9a1c* mutant and *col9a1c; csf1ra* double-mutant backgrounds. The density of H2B-RFP-positive nuclei was quantified as the number of nuclei per 100,000 μm². n=5 fish per genotype. (E–G) Representative confocal MIP images of the caudal fin tips of wild-type (E), *col9a1c* mutant (F) and *col9a1c; csf1ra* double-mutant (G) zebrafish stained with Alizarin Red S (bone matrix, magenta) and DAF (collagenous structures, including actinotrichia and portions of the fin-ray bone margins, green). Yellow and blue dashed boxes indicate the areas shown at higher magnification in E’–G’ and E”–G”, respectively. Scale bars: 200 μm. (E’–G”) Magnified confocal MIP images of the distal region indicated by the yellow dashed boxes (E’–G’) and the proximal region indicated by the blue dashed boxes (E”–G”) in E–G, together with the corresponding transverse optical sections. White dashed lines indicate the positions of the transverse optical sections. Scale bars: 50 μm (MIP images) and 20 μm (transverse optical sections). (H) Actinotrichia distribution area in the caudal fin tips of wild-type, *csf1ra* mutant, *col9a1c* mutant and *col9a1c; csf1ra* double-mutant zebrafish. The actinotrichia distribution area was defined as the area occupied by DAF-positive actinotrichia. n=4 fish per genotype.

To investigate how the increased abundance of TRAP-positive cells affects actinotrichia in *col9a1c* mutants, we genetically suppressed these cells. We focused on *csf1ra*, which encodes colony-stimulating factor 1 receptor a. Previous studies have shown that *csf1ra* mutants exhibit reduced osteoclast numbers and markedly decreased TRAP activity (Chatani et al., 2011). We generated *col9a1c; csf1ra* double mutants and examined TRAP-positive cells in the distal fin region. In these mutants, Lifeact-GFP signals appeared fragmented and individual cell outlines were difficult to distinguish (Fig. 3C). To assess whether TRAP-positive cell abundance was reduced, we quantified the density of H2B-RFP-positive nuclei in the distal fin region using the TRAP reporter line. Nuclear density was significantly increased in *col9a1c* mutants compared with wild-type fish and significantly decreased in double mutants compared with *col9a1c* mutants (Fig. 3D).

We next examined actinotrichia distribution by DAF staining. In wild-type fins, actinotrichia extended distally beyond the fin-ray bone tips into the thin distal fin tissue (Fig. 3E). In *col9a1c* mutants, the tissue distal to the fin-ray bones was shorter. Consistent with previous reports (Nakagawa et al., 2022), actinotrichia exhibited reduced size and abnormal orientation (Fig. 3F). In *col9a1c; csf1ra* double-mutant fins, actinotrichia showed similar size and orientation abnormalities to those in *col9a1c* mutants, but their distribution extended further proximally (Fig. 3G). Cross-sectional images of double-mutant fins revealed that actinotrichia in the expanded region were in the mesenchyme adjacent to the inner side of the hemi-rays, indicating that the overlap region between actinotrichia and fin-ray bones extended proximally in double mutants (Fig. 3E’ –G”). To quantitatively evaluate these differences, we measured the area occupied by DAF-positive actinotrichia in z-projection images. For each fish, the actinotrichia-positive areas associated with the D1-D3 fin rays were measured and averaged. The actinotrichia distribution area was significantly increased in double mutants compared with *col9a1c* mutants, wild-type fish, and *csf1ra* mutants. No significant difference was detected between wild-type fish and *csf1ra* mutants (Fig. 3H). To determine whether the increased abundance of TRAP-positive cells contributes to skeletal abnormalities in *col9a1c* mutants, we compared fin skeletal morphology among the four genotypes (Fig. S2). As previously reported, *col9a1c* mutants exhibited impaired radial expansion of fin rays along the dorsoventral axis (Nakagawa et al., 2022). However, similar abnormalities were also observed in double mutants, indicating that suppressing the increase in TRAP-positive cells did not restore normal fin skeletal morphology in the *col9a1c* mutants. Together, these results indicate that reducing TRAP-positive cell abundance in *col9a1c* mutants expands the actinotrichia distribution area without restoring normal actinotrichia size and orientation or normal fin skeletal morphology.

### Pre-existing actinotrichia persist proximally in *col9a1c; csf1ra* double-mutant fins during fin growth

As shown in Fig. 3, reducing TRAP-positive cell abundance through *csf1ra* deficiency expanded the actinotrichia distribution area proximally in *col9a1c* mutants. This expansion raised the possibility that pre-existing actinotrichia had escaped degradation by TRAP-positive cells and persisted in the proximal region of double-mutant fins. To test this prediction, we used pulse-chase labeling to determine where pre-existing actinotrichia were located relative to the fin-ray bones at the end of the chase and to compare their distribution with that of newly formed actinotrichia. The pulse-chase analysis in Fig. 1 showed that DAR-labeled pre-existing actinotrichia in juvenile *col9a1c* mutants had almost completely disappeared by 4 days after labeling. We therefore used a 4-day chase period to compare wild-type fish, *csf1ra* mutants, and *col9a1c; csf1ra* double mutants. Fish were first labeled with DAR and then maintained in fresh tank water for 4 days before labeling with DAF and fixation (Fig. 4A). At fixation, the DAR signal identified pre-existing actinotrichia that had been labeled 4 days earlier, whereas the DAF signal visualized both pre-existing and newly formed actinotrichia. In wild-type fish, the distal ends of DAR-labeled fin-ray bones after the 4-day chase were used to estimate the positions of the fin-ray bone tips at day 0 (Fig. 4F, white arrowheads). Based on the pattern of fin-ray bone growth, DAF-positive but DAR-negative bone regions were interpreted as regions newly formed during the 4-day chase period (Fig. 4G). The proximal ends of DAR-labeled pre-existing actinotrichia were located clearly distal to the estimated day 0 bone tips (Fig. 4F, G). After the 4-day chase, DAR-labeled actinotrichia were still present at the fin tips (Fig. 4B, F). The DAR and DAF signals in actinotrichia overlapped almost completely (Fig. 4C, G). In *csf1ra* mutants, the distribution patterns of DAR and DAF signals were similar to those in wild-type fish (Fig. S3). These observations indicate that pre-existing actinotrichia were retained at the fin tips after the 4-day chase in both wild-type and *csf1ra* mutant fins. In *col9a1c; csf1ra* double-mutant fins, DAF-positive but DAR-negative bone regions were observed distal to the estimated positions of the fin-ray bone tips at day 0 (Fig. 4H, white arrowheads), as in wild-type and *csf1ra* mutant fins. This labeling pattern indicates that fin-ray bones elongated distally during the 4-day chase (Fig. 4H, I). In contrast, the distribution of actinotrichia in double-mutant fins differed markedly from that in wild-type fins (Fig. 4D, E). After the 4-day chase, DAR-labeled actinotrichia in double-mutant fins were located near the estimated positions of the fin-ray bone tips at day 0 (Fig. 4H). DAF-positive but DAR-negative actinotrichia were observed around the fin-ray bone regions that had formed during the 4-day chase (Fig. 4I). These actinotrichia were interpreted as having formed during the chase period. Thus, the expanded actinotrichia distribution in double-mutant fins comprised pre-existing actinotrichia near the estimated day 0 bone tips and newly formed actinotrichia farther distally. Suppressing the increase in TRAP-positive cells in *col9a1c* mutants revealed that pre-existing actinotrichia failed to keep pace with the growing fin tips.

**Figure 4.**
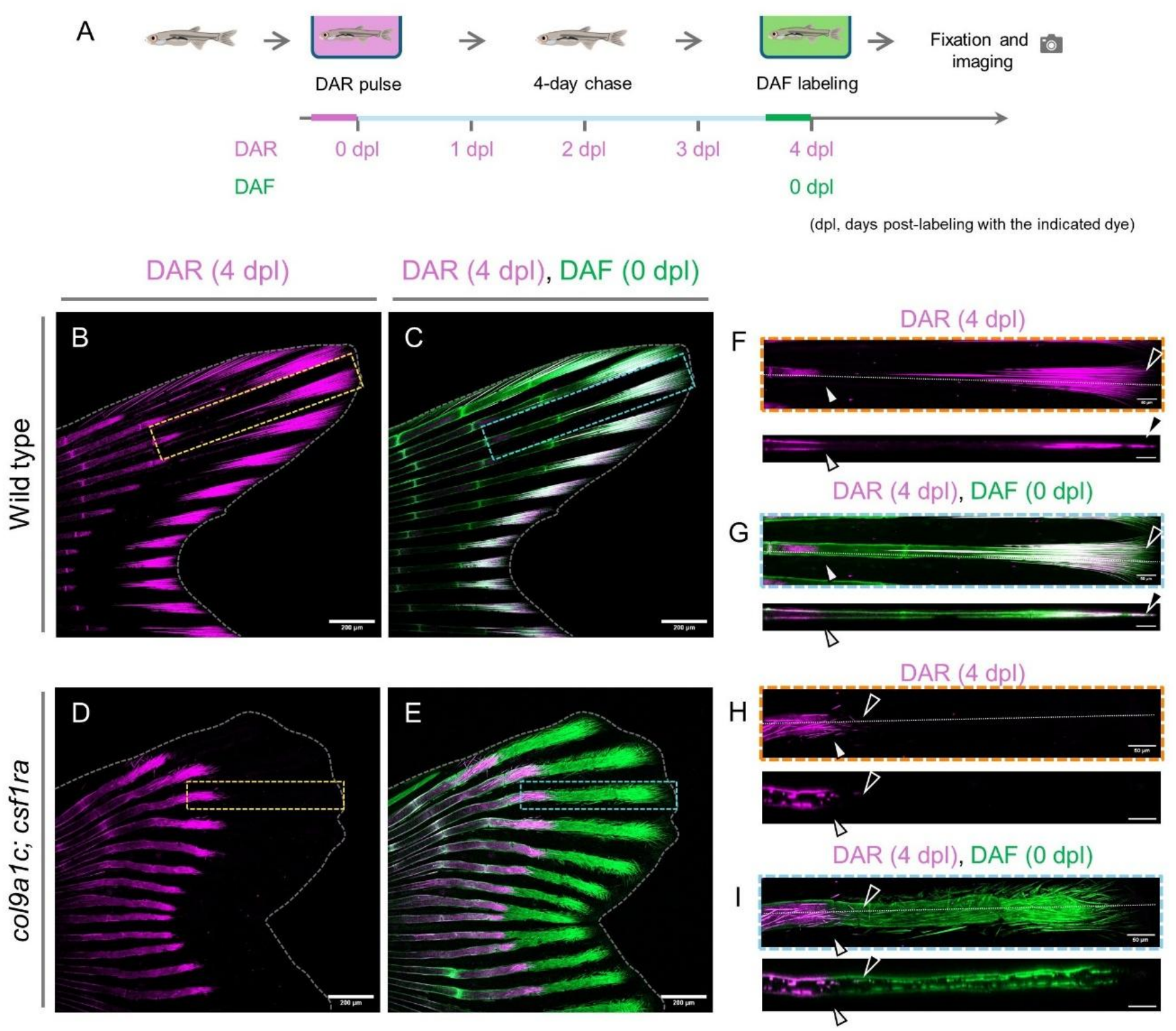
Pre-existing and newly formed actinotrichia are spatially segregated along the proximodistal axis in *col9a1c; csf1ra* mutants. (A) Schematic workflow for DAR pulse-chase analysis combined with DAF labeling in juvenile zebrafish. dpl, days post-labeling with the indicated dye. (B–E) Representative confocal MIP images of pulse-chased caudal fins of wild-type (B, C) and *col9a1c; csf1ra* double-mutant (D, E) zebrafish. Gray dashed lines indicate the fin outlines. Scale bars: 200 μm. (B, D) DAR signals from collagenous structures pulse-labeled at 0 dpl and imaged at 4 dpl (magenta). Yellow dashed boxes indicate the areas shown at higher magnification in F and H, respectively. (C, E) Merged DAR (magenta) and DAF (green) signals. DAR-labeled structures were imaged at 4 dpl, whereas DAF labeling was performed immediately before fixation and imaging (0 dpl). Blue dashed boxes indicate the areas shown at higher magnification in G and I, respectively.

### Mesenchymal cell-actinotrichia adhesion patterns are impaired in *col9a1c* mutants

The pulse-chase experiments revealed that pre-existing actinotrichia failed to undergo the distal displacement normally associated with fin growth in *col9a1c* mutants (Figs. 1 and 4). We previously showed that fin MCs closely interact with actinotrichia *in vivo*, extending pseudopodia around multiple fibers and can actively reposition actinotrichia in culture conditions (Kuroda et al., 2020). These observations suggest that MCs may contribute to the positioning and dynamics of actinotrichia during fin growth. We therefore asked whether interactions between MCs and actinotrichia are altered in *col9a1c* mutant fins. To visualize potential sites of interaction, we analyzed the localization of Paxillin (Pxn), a core focal adhesion protein that links the actin cytoskeleton to the extracellular matrix through integrin-based adhesions (Kanchanawong and Calderwood, 2023; Turner, 2000; Xue et al., 2023). We generated a transgenic line expressing Pxna-GFP in fin MCs.

To validate the subcellular localization of Pxna-GFP, we isolated MCs from the fin folds of transgenic fish and observed them in primary culture. Pxna-GFP accumulated at the termini of actin bundles near the cell periphery, a localization pattern characteristic of FAs (Fig. 5A). We next examined the spatial organization of Pxna-GFP relative to actinotrichia in the distal caudal fins of 3 wpf control and *col9a1c* mutant fish (Fig. 5B, C). In control fins, Pxna-GFP formed elongated accumulations along the spaces between adjacent actinotrichia near the distal ends of fin rays (Fig. 5D, D’). In *col9a1c* mutants, Pxna-GFP signals were detected in the corresponding region but failed to form the well-defined accumulations observed in control fins (Fig. 5F, F’). In transverse cross-sectional images of control fins, Pxna-GFP was locally enriched along parts of the outlines of individual actinotrichia (Fig. 5D, D’, insets). In mutant fins, Pxna-GFP signals were distributed more broadly around actinotrichia and showed a weaker correspondence to the outlines of individual actinotrichia (Fig. 5F, F’, insets). In representative fluorescence intensity profiles from control fins, Pxna-GFP exhibited a series of discrete peaks (Fig. 5E). Along portions of the profile, peaks of DAR fluorescence were positioned between adjacent Pxna-GFP peaks (Fig. 5E’). In contrast, Pxna-GFP signals in mutant fins remained elevated over broader regions (Fig. 5G), and the alternating arrangement of Pxna-GFP and DAR peaks was less apparent (Fig. 5G’). At the distal fin tip, Pxna-GFP-positive structures in control fins appeared as elongated bands aligned with regularly oriented actinotrichia (Fig. 5H, H’). In contrast, MCs in the corresponding region of *col9a1c* mutant fins exhibited a more rounded morphology and lacked similarly elongated Pxna-GFP-positive structures (Fig. 5I, I’).

**Figure 5.**
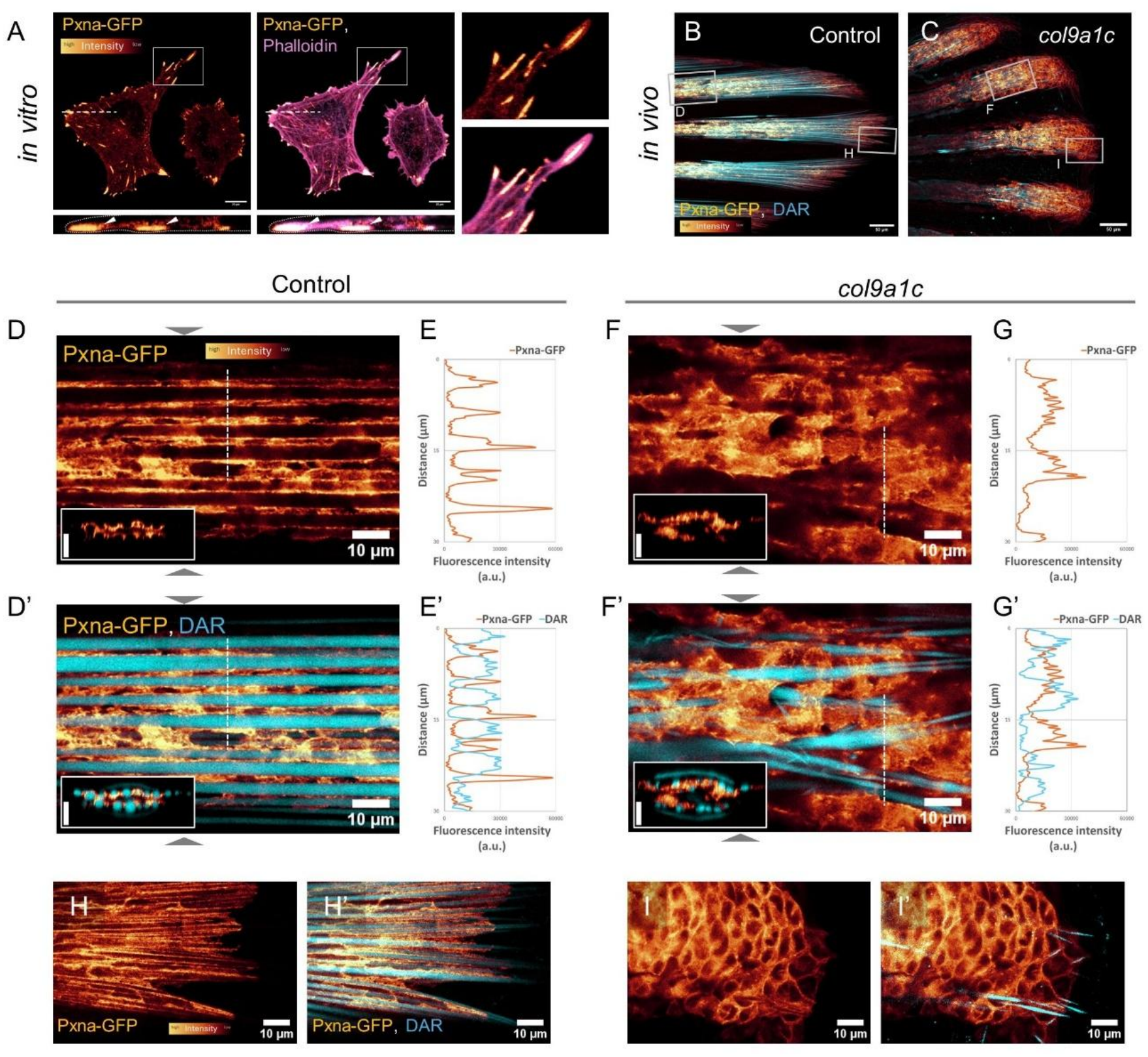
Association of paxillin-positive adhesions with actinotrichia is disorganized in *col9a1c* mutant fins. (A)Representative confocal image of fin mesenchymal cells (MCs) isolated from Pxna-GFP transgenic zebrafish and cultured *in vitro*. Pxna-GFP fluorescence is displayed in pseudocolor, and F-actin was stained with phalloidin (magenta). The boxed region is shown at higher magnification. White dashed lines indicate the positions of optical sections shown below. White arrowheads indicate Pxna-GFP-enriched puncta at the basal cell surface. Scale bars: 20 μm. (B, C) Representative confocal MIP images of caudal fin tips in Pxna-GFP transgenic zebrafish with control (B) and *col9a1c* mutant (C) backgrounds at 3 wpf. Pxna-GFP in fin mesenchymal cells and DAR-labeled actinotrichia are shown. White boxes in B and C indicate the regions shown at higher magnification in the corresponding panels D–D’, H–H’ and F–F’, I–I’, respectively. Scale bars: 50 μm. (D–G) Confocal xy sections near fin-ray bone tips in control (D, D’) and *col9a1c* mutant (F, F’) fins. D and F show Pxna-GFP alone, whereas D’ and F’ show merged Pxna-GFP and DAR signals. Gray arrowheads indicate the positions of transverse optical sections. White dashed lines indicate the positions used for fluorescence intensity profiling. Scale bars: 10 μm. (E, E’, G, G’) Representative fluorescence intensity profiles measured along the dashed lines in D, D’, F, and F’. E and G show Pxna-GFP intensity profiles, whereas E’ and G’ show corresponding Pxna-GFP (orange) and DAR (blue) intensity profiles. (H–I’) Confocal xy sections at distal fin tips in control (H, H’) and *col9a1c* mutant (I, I’) fins. H and I show Pxna-GFP alone, whereas H’ and I’ show merged Pxna-GFP and DAR signals. Scale bars: 10 μm.

To further examine the spatial relationship between MCs and actinotrichia under conditions in which abnormal TRAP-positive cell accumulation was suppressed, we performed TEM analysis of fin tips from *csf1ra* mutants and *col9a1c; csf1ra* double mutants (Fig. S4). In *csf1ra* mutant fins, MCs and actinotrichia were densely packed between the hemirays, with MCs in close contact with actinotrichia, as observed in wild-type fins (Figs. 2A-A’’ and S4A-A’’). In contrast, MCs and actinotrichia were more sparsely arranged in *col9a1c; csf1ra* double-mutant fins and were often separated by interstitial spaces (Fig. 4SB-B’’). Together, these observations indicate disruption of the characteristic enrichment of Pxna-GFP along actinotrichia in *col9a1c* mutant fins and a loss of the normally compact organization of the fin mesenchyme in *col9a1c; csf1ra* double-mutant fins. These changes in Pxna-GFP localization and mesenchymal organization suggest that interactions between MCs and actinotrichia are compromised, potentially contributing to the abnormal behavior of actinotrichia during fin growth.

---

**Figure S1.**
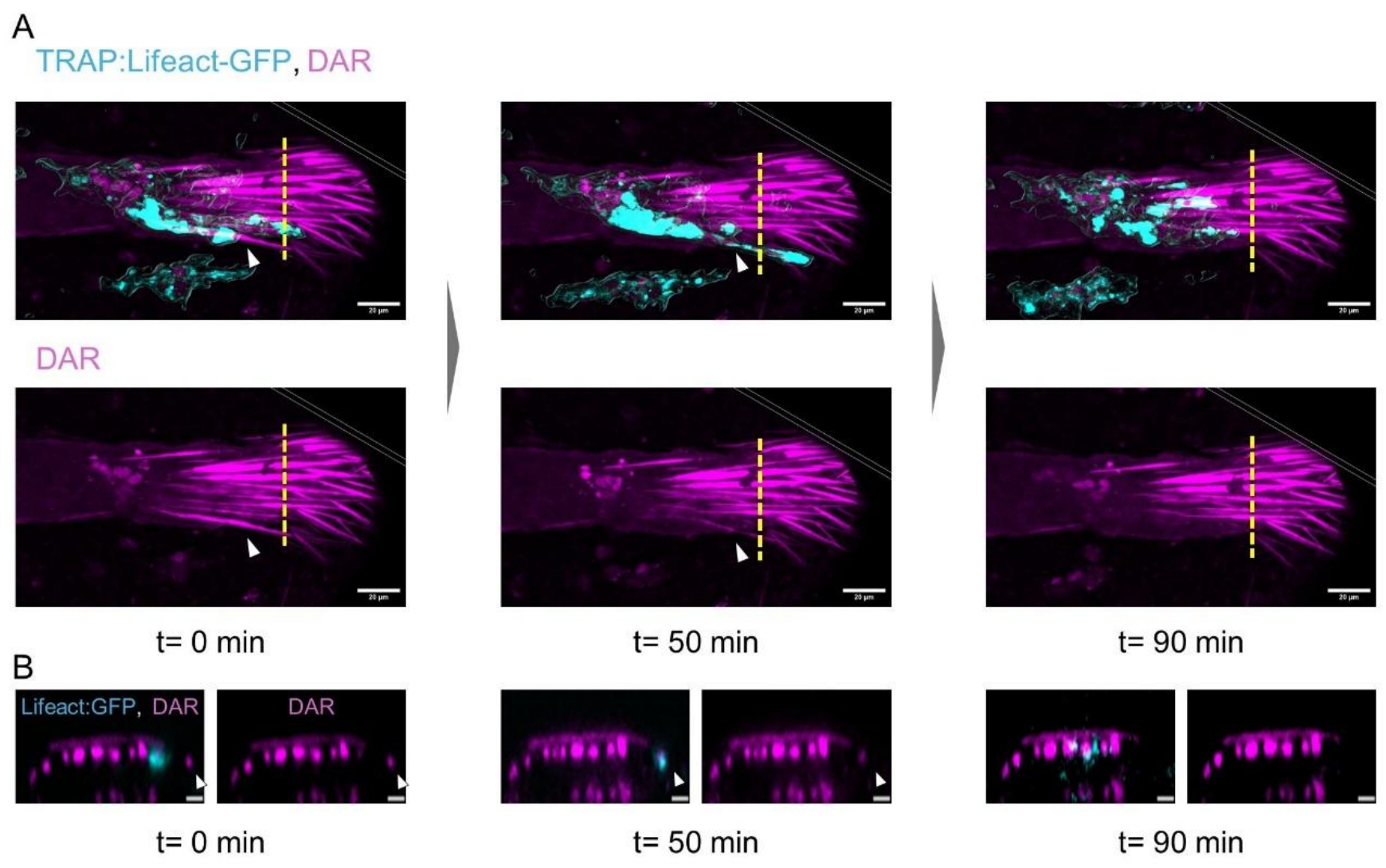
Related to Figure 3. TRAP-positive cells directly mediate actinotrichia degradation in *col9a1c* mutants. (A) Ex vivo live imaging of interactions between TRAP-positive cells and actinotrichia in *col9a1c* mutant caudal fins. Three-dimensional confocal images showing surface-rendered TRAP-positive cells (cyan) together with DAR-labeled actinotrichia (magenta) at 0, 50, and 90 min are shown. Yellow dashed lines indicate the positions of the transverse optical sections shown in B. Scale bars: 20 μm. (B) Corresponding transverse optical sections at the positions indicated by the yellow dashed lines in A at 0, 50, and 90 min. Merged TRAP:Lifeact-GFP (cyan) and DAR (magenta) signals are shown in the left images, and DAR signals alone are shown in the right images. White arrowheads in A and B indicate actinotrichia undergoing degradation. Scale bars: 5 μm.

**Figure S2.**
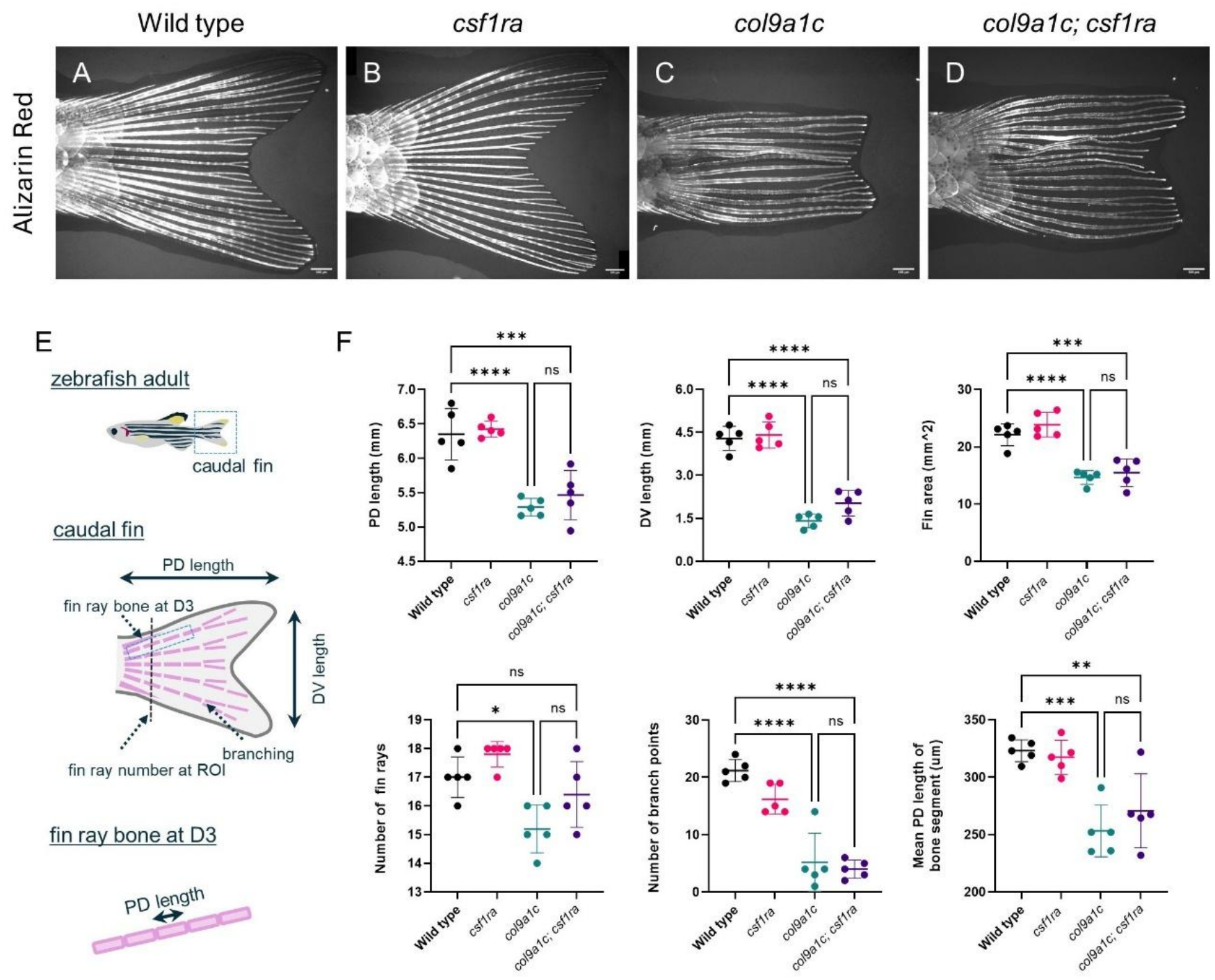
Related to Figure 3. Suppression of TRAP-positive cells does not rescue skeletal morphological abnormalities in *col9a1c* mutants. (A–D) Representative fluorescence images of Alizarin Red-stained caudal fins from wild-type (A), *csf1ra* mutant (B), *col9a1c* mutant (C), *col9a1c; csf1ra* double-mutant (D) zebrafish with a standard length (SL) of 2.2 ± 0.1 cm. Scale bars: 500 μm. (E–F) Quantification of fin skeletal morphology. (E) Schematic illustrating the morphological parameters quantified in the caudal fin. (F) Quantification of proximodistal (PD) length, dorsoventral (DV) length, fin area, number of fin rays, number of branch points, and mean PD length of five bone segments in the D3 fin ray. n=5 fish per genotype.

**Figure S3.**
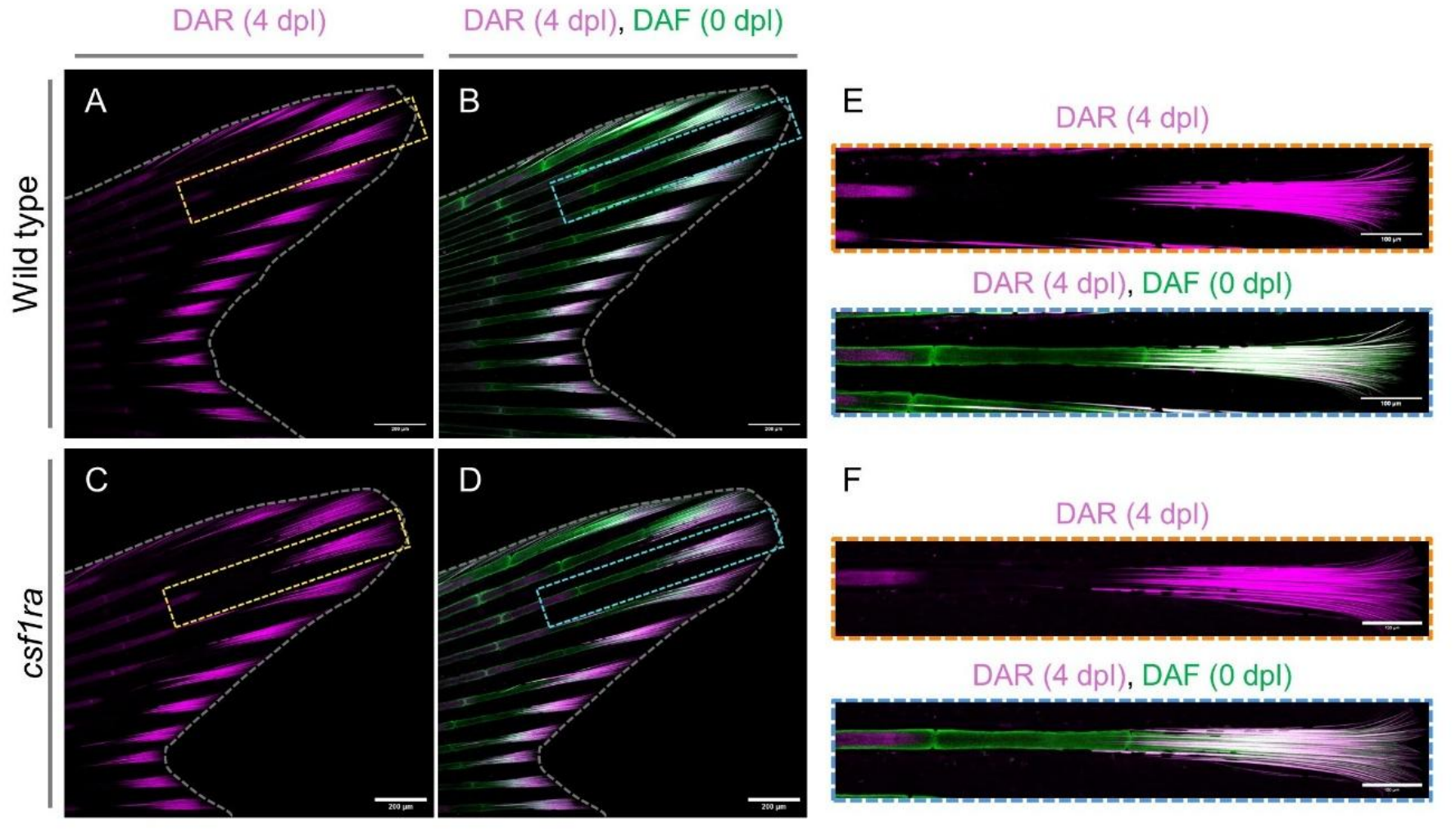
Related to Figure 4. Actinotrichia dynamics in *csf1ra* mutants are similar to those in wild-type zebrafish. (A–D) Representative confocal MIP images of pulse-chased caudal fins from wild-type (A, B) and *csf1ra* mutant (C, D) after a 4-day chase. Gray dashed lines indicate the fin outlines. Scale bars: 200 μm. dpl, days post-labeling with the indicated dye. (A, C) DAR signals from collagenous structures pulse-labeled at 0 dpl and imaged at 4 dpl (magenta). Yellow dashed boxes indicate the areas shown at higher magnification in the upper images of E and F, respectively. (B, D) Merged DAR (magenta) and DAF (green) signals. DAR-labeled structures were imaged at 4 dpl, whereas DAF labeling was performed immediately before fixation and imaging (0 dpl). Blue dashed boxes indicate the areas shown at higher magnification in the lower images of E and F, respectively. (E, F) Magnified confocal MIP images of the boxed regions in wild-type (E) and *csf1ra* mutant (F) caudal fins. Scale bars: 100 μm.

**Figure S4.**
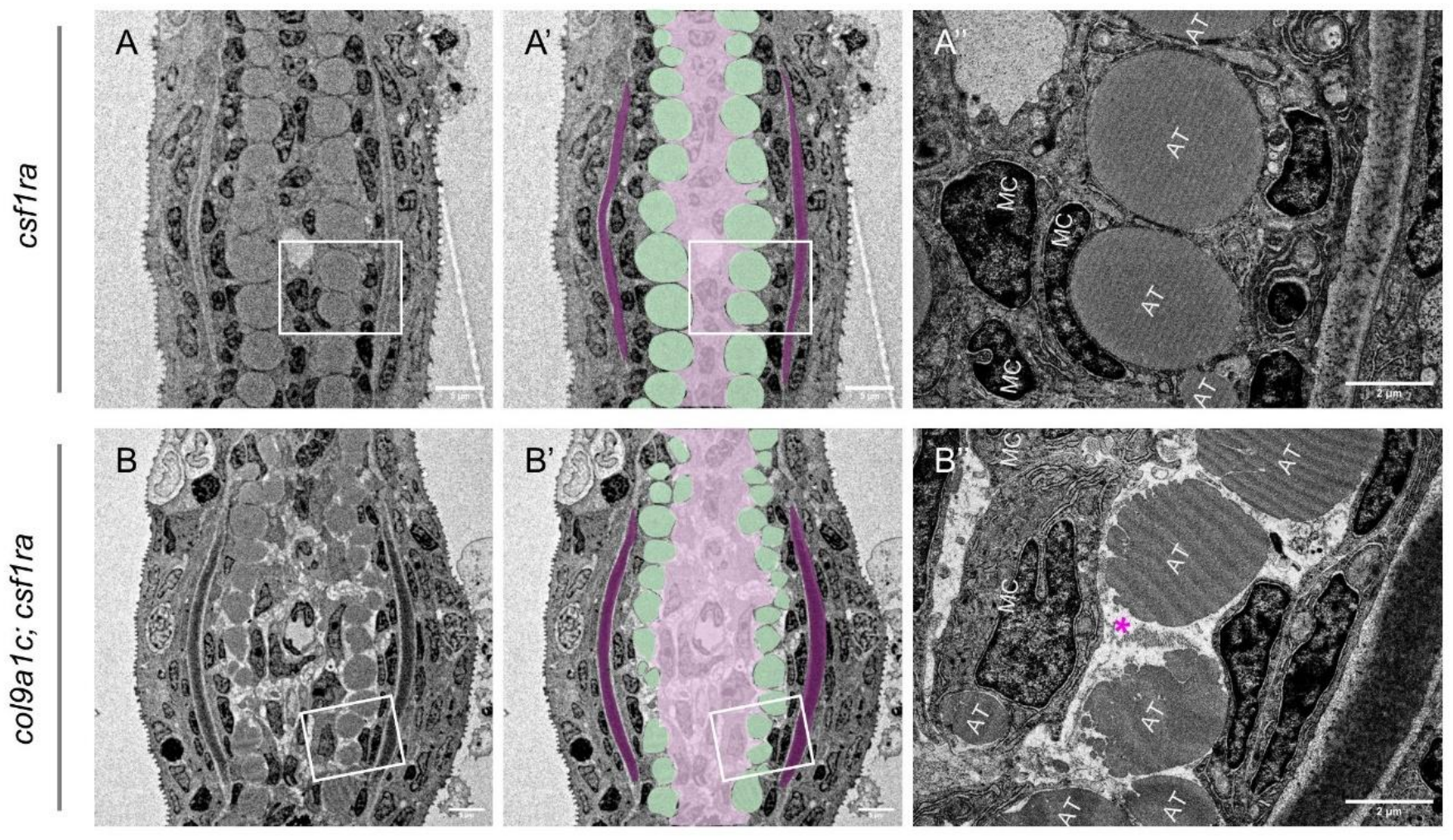
Related to Figure 5. Reduced association between mesenchymal cells and actinotrichia in *col9a1c; csf1ra* double-mutant fins. (A–B’’) TEM analysis of the caudal fin tip region in *csf1ra* mutant control (A–A’’) and *col9a1c; csf1ra* double-mutant (B–B’’) zebrafish at 1 mpf. (A, B) Overview images. (A’, B’) False-colored images highlighting hemirays (dark purple), actinotrichia (green), and the regions between the actinotrichia layers where mesenchymal cells are located (light purple). White boxes indicate the regions shown at higher magnification in A’’ and B’’. (A’’, B’’) Higher-magnification images showing actinotrichia (AT) and mesenchymal cells (MC). The magenta asterisk indicates a region of reduced electron density in the double mutant where MCs do not appear to be in direct contact with actinotrichia. Such regions may contain interstitial ECM. Scale bars: 5 μm (A, A’, B, B’) and 2 μm (A’’, B’’).

## Discussion

This study demonstrated that Col9a1c is required for the maintenance of pre-existing actinotrichia at the tips of growing caudal fins. Pulse-chase analysis using DAR revealed that pre-existing actinotrichia were maintained at the growing fin tip in wild-type fish, whereas labeled pre-existing actinotrichia largely disappeared within a short period and new actinotrichia formed at the fin tip in *col9a1c* mutants (Fig. 1). Concomitantly, the density of TRAP-positive cells, which play a central role in actinotrichia degradation, was increased at the fin tip in *col9a1c* mutants. This increase was suppressed by *csf1ra* deficiency (Fig. 3). Notably, in *col9a1c*; *csf1ra* double mutants, labeled pre-existing actinotrichia persisted in more proximal fin regions, while new actinotrichia were formed at growing fin tip (Fig. 4). Together, these results indicate that, in the absence of Col9a1c, pre-existing actinotrichia fail to keep pace with the growing fin tip even when they persist within the tissue. In addition, our observations of Pxna localization in MCs and the spatial relationship between MCs and actinotrichia suggest that Col9a1c may contribute to the maintenance of pre-existing actinotrichia at the fin tip by supporting interactions between MCs and actinotrichia (Figs. 5, S4).

Actinotrichia are radially arranged between the distal ends of the fin rays and the caudal fin tip, providing structural support for the distal fin tissue (Becerra et al., 1983; Marí-Beffa and Murciano, 2010). The absence or structural abnormalities of actinotrichia are associated with defects in fin and fin-ray morphology, indicating that proper actinotrichia formation is critical for normal fin morphogenesis (Durán et al., 2011; Hanzelova et al., 2026; Miyamoto et al., 2026; Tanimoto et al., 2026; Zhang et al., 2010). Similarly, *col9a1c* mutants exhibit abnormalities in both the size and orientation of actinotrichia as well as in fin-ray morphology (Huang et al., 2009; Nakagawa et al., 2022). These findings suggest that the regular arrangement of actinotrichia at the fin tip may contribute to normal fin-ray elongation. An important question, therefore, is how this radial orientation is maintained as the caudal fin grows and its tip shifts distally. Our previous pulse-chase analysis demonstrated that pre-existing actinotrichia move distally during caudal fin growth, that new actinotrichia form between adjacent pre-existing actinotrichia, and that individual actinotrichia elongate predominantly at their proximal ends (Kuroda et al., 2024). These observations suggest that new actinotrichia formed between radially arranged pre-existing actinotrichia also move distally as they elongate, allowing additional actinotrichia to be inserted between them. Repetition of this process could allow the radial orientation of actinotrichia to be propagated into newly formed regions of the fin, thereby maintaining the planar shape of the fin tip and providing a scaffold for fin-ray elongation (Fig. 6, left, wild type). The concept that pre-existing collagen matrices serve as templates for subsequent tissue growth has also been proposed in the developing cornea and tendon (Kalson et al., 2015; Trelstad and Coulombre, 1971). In contrast to the proposed wild-type process, pre-existing actinotrichia failed to keep pace with the growing fin tip in the absence of Col9a1c, even when their degradation was suppressed (Figs. 1, 4). If pre-existing actinotrichia provide orientation cues for newly forming actinotrichia, their loss from the growing fin tip may disrupt the propagation of radial orientation in *col9a1c* mutants, even though new actinotrichia continue to form at the fin tip (Fig. 6, left, *col9a1c*).

**Figure 6.**
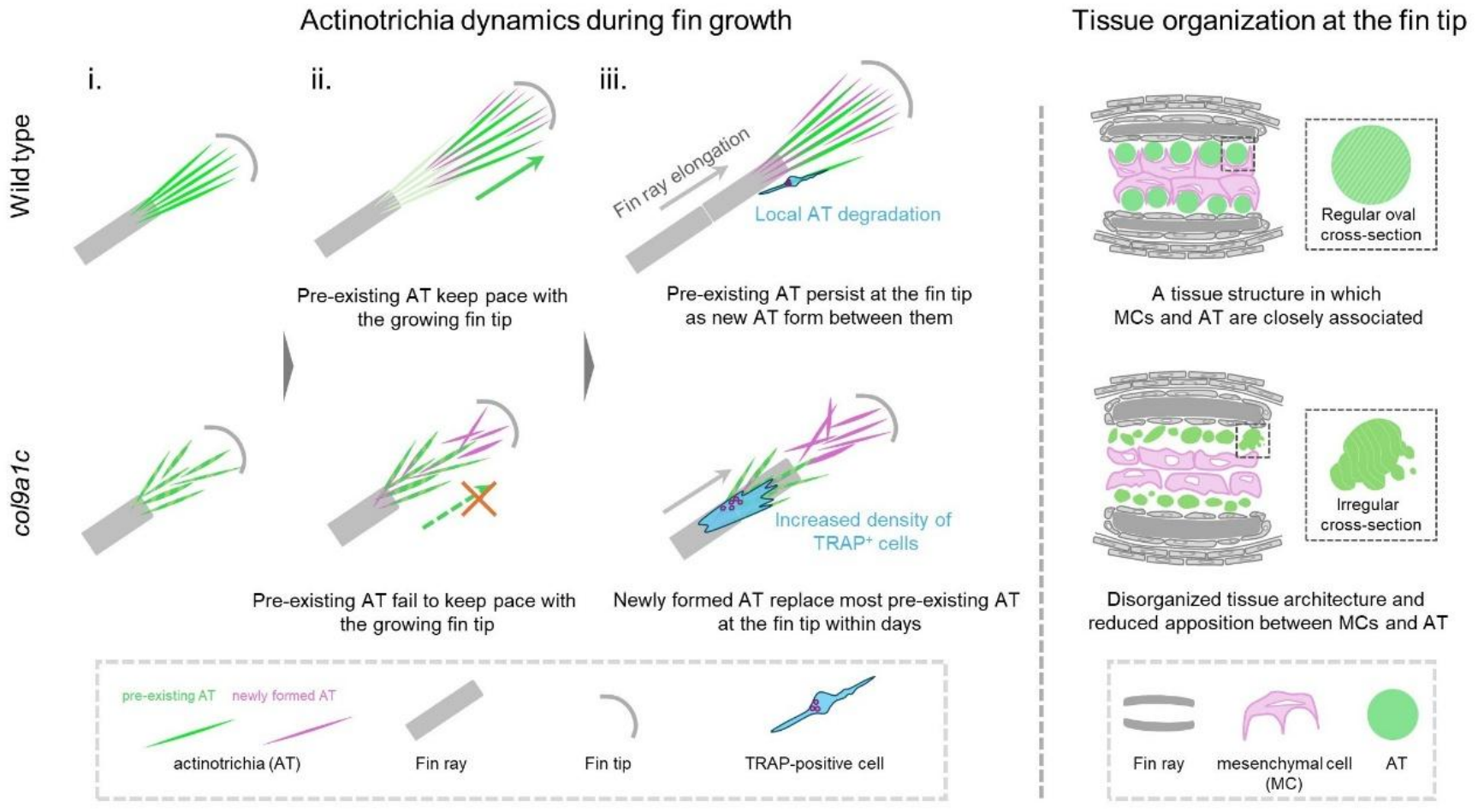
Schematic diagram of actinotrichia dynamics and tissue organization at the growing fin tip in wild-type and *col9a1c* mutant fish. (Left) Changes in the distribution of pre-existing actinotrichia (AT, green) and newly formed AT (magenta) as the fin grows. (i) Initial arrangement. (ii) In wild-type fins, pre-existing AT shift distally, keeping pace with the growing fin tip. In *col9a1c* mutants, pre-existing AT fail to keep pace with the growing fin tip and remain in more proximal positions. (iii) In wild-type fins, pre-existing AT persist at the growing fin tip while AT undergo asymmetric growth toward their proximal ends and new AT are inserted between pre-existing AT. Together, these processes may help maintain the radial orientation of AT. TRAP-positive cells degrade some AT locally. In *col9a1c* mutants, newly formed AT replace most pre-existing AT at the fin tip within a few days. Large TRAP-positive cells may contribute to the degradation of pre-existing AT left behind as the fin tip grows. In both genotypes, fin rays elongate through the deposition of bone matrix at their distal ends. (Right) Schematic transverse sections of the fin tip illustrate mesenchymal cell (MC) contacts AT and the cross-sectional profiles of individual AT. In wild-type fins, MCs are closely apposed to AT between the hemirays, and individual AT have regular oval cross-sectional profiles. In *col9a1c* mutants, MCs are less closely apposed to AT, and individual AT have irregular cross-sectional profiles.

Our observations suggest that Col9a1c supports the maintenance of pre-existing actinotrichia at the growing fin tip through at least two mechanisms. One involves interactions between MCs and actinotrichia, whereas the other involves the structural integrity of actinotrichia themselves (Figs. 2, 6 right, S4). In control fish, Pxna-GFP in MCs accumulated along actinotrichia, whereas this characteristic localization pattern was not observed in *col9a1c* mutants (Fig. 5D–G′). Furthermore, TEM analysis revealed more prominent interstitial spaces between MCs and actinotrichia in *col9a1c; csf1ra* double-mutant fins compared with in wild-type and *csf1ra* mutant fins (Figs. 2A–A′, S4). These observations suggest that Col9a1c deficiency impairs the interactions between MCs and actinotrichia. In mammalian cartilage, studies in type IX collagen-deficient mice have demonstrated that type IX collagen is important for the long-term stability of the cartilage matrix (Fässler et al., 1994; Hagg et al., 1997). As a member of the FACIT collagen family, type IX collagen is thought to contribute to this stability by mediating interactions between collagen fibrils and surrounding ECM molecules (Zaucke and Grässel, 2009). For example, Matrilin-3 binds directly to type IX collagen, and its incorporation into the cartilage matrix is impaired in mice lacking type IX collagen (Budde et al., 2005). Furthermore, integrin-mediated cell adhesion to cartilage collagen fibrils has been shown to depend on non-collagenous ECM components associated with the fibril surface (Woltersdorf et al., 2017). Type IX collagen deficiency in mice also results in disrupted columnar organization of growth plate chondrocytes and an altered β1 integrin immunostaining pattern (Dreier et al., 2008). These findings raise the possibility that Col9a1c similarly contributes to interactions between MCs and actinotrichia by organizing ECM components associated with the actinotrichia surface in zebrafish fins. The morphology of actinotrichia themselves may also influence their contact with MCs. Actinotrichia exhibited irregular morphology in *col9a1c* mutants. Importantly, this abnormality was also observed in *col9a1c; csf1ra* double mutants, in which the increase in TRAP-positive cell density was suppressed (Figs. 2B–B″, S4B–B″). Thus, the morphological abnormality is unlikely to be solely a consequence of the increased abundance of actinotrichia-degrading cells. Instead, one possible explanation is that alterations in the surface morphology of actinotrichia caused by Col9a1c deficiency interfere with the ability of MC protrusions to wrap around actinotrichia. Such impaired MC–actinotrichia interactions may contribute to the failure of pre-existing actinotrichia to keep pace with the growing fin tip. Taken together, these findings suggest that Col9a1c may support the maintenance of pre-existing actinotrichia at the growing fin tip by maintaining their structural organization and interactions with MCs. Future studies combining live imaging of MC–actinotrichia contacts with pulse-chase tracking of pre-existing actinotrichia could determine whether persistent contact with MCs is required for actinotrichia to remain associated with the growing fin tip.

The abnormal accumulation of TRAP-positive cells at the fin tip contributes to the rapid disappearance of pre-existing actinotrichia in *col9a1c* mutants. This interpretation is supported by the persistence of pre-existing actinotrichia in *col9a1c; csf1ra* double mutants (Figs. 3, 4) and our live imaging observations of actinotrichia degradation by TRAP-positive cells (Fig. S1), consistent with our previous findings (Kuroda et al., 2024). TEM analysis of *col9a1c* mutant fins revealed multiple large cells extending protrusions along the surface of actinotrichia, with distinct spaces at the cell–fibril interface (Fig. 2B–B″). In contrast, no such large cells were observed in the TEM images of *col9a1c; csf1ra* double-mutant fins (Fig. S4). The morphological features of these large cells resembled those of osteoclasts actively resorbing their extracellular matrix substrates (Buccione et al., 2004; Stenbeck, 2002). CSF1R-mediated signaling is involved in the survival and differentiation of myeloid lineage cells, including macrophages and osteoclasts (Mun et al., 2020). Zebrafish *csf1ra* mutants have been reported to exhibit reduced osteoclast numbers (Caetano-Lopes et al., 2020; Chatani et al., 2011). The suppression of the increase in TRAP-positive cell density by *csf1ra* deficiency in our study (Fig. 3A–D) further supports the possibility that actinotrichia-degrading TRAP-positive cells are of myeloid origin. Interestingly, new actinotrichia formed at the fin tip even in the presence of persistent pre-existing actinotrichia in *col9a1c; csf1ra* double mutants (Fig. 4E, I). Furthermore, newly formed actinotrichia occupied a substantial portion of the distal fin region in *col9a1c* mutants (Fig. 1F). Although we did not quantify the rate of actinotrichia formation, the continued formation of new actinotrichia at the fin tip despite the impaired maintenance of pre-existing actinotrichia raises the possibility that actinotrichia formation is enhanced in response to actinotrichia loss. Notably, MCs involved in actinotrichia production also exhibited altered morphology at the fin tip in *col9a1c* mutants compared with control fish (Fig. 5H–I′). Whether these morphological changes are a consequence of the loss of pre-existing actinotrichia or are associated with changes in fibril formation remains unclear. An intriguing possibility is that a homeostatic mechanism maintains the amount of actinotrichia at the fin tip and promotes the formation of new actinotrichia in response to their loss in *col9a1c* mutants. Future studies examining collagen production by MCs and basal keratinocytes, the principal cell types involved in actinotrichia formation (Durán et al., 2011; Kuroda et al., 2018), could reveal whether a compensatory mechanism promotes new actinotrichia formation following the loss of pre-existing actinotrichia.

This study demonstrated that Col9a1c is required for the maintenance of pre-existing actinotrichia at the growing caudal fin tip. Even when the increase in TRAP-positive cell density was suppressed and pre-existing actinotrichia persisted within the tissue, they failed to keep pace with the growing fin tip. Our observations of Pxna localization in MCs and the spatial relationship between MCs and actinotrichia suggest that Col9a1c may facilitate the redistribution of pre-existing actinotrichia during fin growth by supporting interactions between MCs and actinotrichia. Future studies should examine whether Col9a1c contributes to these interactions through the molecular organization of the ECM surrounding actinotrichia and the structural properties of actinotrichia themselves. Furthermore, a future research question is whether pre-existing actinotrichia maintained at the growing fin tip provide orientation cues for newly forming actinotrichia, thereby contributing to normal fin-ray elongation.

## Materials and Methods

### Zebrafish husbandry

Zebrafish were maintained under standard laboratory conditions at 28°C with a 14-h light/10-h dark photoperiod. AB zebrafish were used as wild-type controls. The following transgenic lines were used in this study: *Tg(5xand1(2p):And1^full^-GFP)* (Kuroda et al., 2020), *Tg(TRAP:lifeact-GFP:ires:H2B-RFP)* (Kuroda et al., 2024). The *col9a1c* mutant line was generated as previously described (Nakagawa et al., 2022). The *csf1ra* mutant (*csf1ra^j4e1^*) has been described previously (Parichy et al., 2000). *col9a1c; csf1ra* double mutant zebrafish were obtained by crossing the two mutant lines. The *col9a1c* mutants were identified based on their characteristic fin phenotype, whereas *csf1ra* mutants were identified based on their characteristic body pigmentation phenotype. For imaging and experimental procedures, zebrafish were anesthetized with tricaine (MS-222) at concentrations adjusted according to body size. All zebrafish experiments were approved by the Animal Care and Use Committee of Osaka University (permit number FBS-14–002-1) and JT Biohistory Research Hall (permit number 43-1).

### Generation of the Pxna–GFP transgenic zebrafish line

The *pxna* coding sequence was amplified by PCR from a zebrafish cDNA library prepared in our laboratory, with the stop codon omitted. The amplified sequence was fused in frame to the EGFP coding sequence to generate Pxna-GFP. The linker between Pxna and EGFP was designed based on the published sequence of pCS2+Paxillin-mKate (Addgene plasmid #105974) (Sidhaye and Norden, 2017). The linker comprised nine amino acids (HPAFLYKGS), the first seven of which were encoded by the attB2-derived sequence. The fusion construct was cloned into a pTol2 vector downstream of the fin mesenchymal cell-specific 5xand1 (MC) promoter (Aramaki and Kondo, 2026) using NEBuilder HiFi DNA Assembly Master Mix (New England Biolabs). The plasmid and Tol2 transposase mRNA were co-injected into one-cell-stage zebrafish embryos at final concentrations of 50 and 25 ng/μL, respectively (Urasaki et al., 2006). Injected embryos were raised to adulthood, and founders were identified by screening their F1 progeny for GFP fluorescence.

### DAR/DAF treatment for collagen visualization

DAR-4M AM (Goryo Chemical, SK1006-01) and DAF-FM DA (Goryo Chemical, SK 100401) were used for whole-body fluorescent labeling of collagen-containing extracellular matrices, including actinotrichia and bone matrix. DAR and DAF stock solutions were diluted in fresh tank water to final concentrations of 10 μM and 5 μM, respectively. Staining solutions were freshly prepared immediately before each experiment. Living zebrafish were immersed in DAR/DAF staining solution in the dark for 12 h or 2 h, respectively. Depending on fish size, staining was performed in 12-well or 6-well flat-bottom microplates (Iwaki). After staining, zebrafish were immediately transferred to fresh tank water and maintained under normal light conditions until imaging.

### Pulse–chase analysis of actinotrichia

For pulse-chase analysis using *Tg(5xand1(2p):And1^full^-GFP)*, wild-type and *col9a1c* mutant zebrafish at 3 weeks post fertilization (wpf) were labeled with DAR as described above. The same individuals were imaged immediately after labeling (0 dps) and re-imaged at 2 and 4 dps. DAR fluorescence was used to trace actinotrichia present at the time of pulse labeling, whereas And1-GFP fluorescence was used to visualize the distribution of actinotrichia at each observation time point. For pulse-chase analysis with DAR/DAF labeling, wild-type, *csf1ra* mutant and *col9a1c; csf1ra* double mutant zebrafish at 3 wpf were first labeled with DAR and maintained in fresh tank water during the chase period. After a 4-day chase period, zebrafish were stained with DAF as described above. DAR fluorescence was used to visualize actinotrichia present at the time of the initial labeling, whereas DAF fluorescence was used to visualize the distribution of actinotrichia at the observation time.

### Transmission electron microscopy

At 1 month post-fertilization (mpf), caudal fin tissue from wild-type, *col9a1c* mutant, *csf1ra* mutant, and *col9a1c; csf1ra* double-mutant zebrafish was fixed overnight at 4°C in 2% glutaraldehyde (GA) and 2% paraformaldehyde (PFA) prepared in 0.1 M cacodylate buffer. Samples were post-fixed in 2% osmium tetroxide (OsO4) in 0.1 M cacodylate buffer for 2 h at 4°C. The specimens were dehydrated through a graded ethanol series (50%, 70%, 90%, and 100%), embedded in Quetol-812 epoxy resin, and polymerized at 60°C for 48 h. Ultrathin sections (70 nm) were cut using a Leica UCT ultramicrotome and stained with 2% uranyl acetate in distilled water for 15 min at room temperature, followed by staining with lead solution for 3 min at room temperature. Sections were examined using a JEOL JEM-1400 Plus transmission electron microscope operated at 100 kV.

### Staining procedures

To visualize bone matrices, zebrafish were stained with Alizarin Red S. For Alizarin Red S staining of fixed samples, zebrafish fins were fixed overnight in 4% paraformaldehyde (PFA) in PBS at 4 °C. A commercially available 0.1% Alizarin Red S aqueous solution (Sigma-Aldrich, 40-1009) was diluted 1:100 with PBS to a final concentration of 0.001%. Fixed fins were stained with this solution at room temperature for 2 h. For skeletal morphology analysis, live zebrafish were immersed in 0.0005% Alizarin Red S solution (Sigma, A5533; diluted in tank water) at 28°C for 2 h. For nuclear staining, samples were incubated with Hoechst 33342 diluted 1:10000 in PBS, followed by washing with PBS. 2 days after plating, cultured fin mesenchymal cells were fixed overnight at 4°C in 2% PFA in PBS. The cells were washed with PBS and incubated overnight at 4°C with Phalloidin-iFluor 594 Reagent (Abcam) diluted 1:1,000 in PBS to visualize F-actin. After washing with PBS, the cells were imaged by confocal microscopy.

### Fluorescence and confocal imaging

A STELLARIS 8 confocal microscope (Leica Microsystems) was used for pulse-chase imaging of *Tg(5xand1(2p):And1^full^-GFP)* zebrafish and fluorescence imaging of *Tg(TRAP:lifeact-GFP:ires:H2B-RFP)* zebrafish. The same microscope was used to image primary cultures of fin mesenchymal cells isolated from *Tg(5xand1(MC):pxna-GFP)* larvae. Images were acquired with LAS X software using HC PL APO CS2 10×/0.40 and 20×/0.75 dry objectives. Excitation wavelengths were 405 nm for Hoechst 33342, 488 nm for GFP, and 561 nm for DAR, RFP, and phalloidin-iFluor 594. An LSM 910 confocal microscope (Carl Zeiss) was used to image DAR-labeled caudal fins, caudal fins double-labeled with DAF and Alizarin Red S, and caudal fins from DAR/DAF pulse-chase experiments. At 3 wpf, Pxna-GFP fluorescence and DAR-labeled actinotrichia were imaged at the caudal fin tips of *col9a1c* heterozygous controls and *col9a1c* mutants carrying *Tg(5xand1(MC):pxna-GFP)*. Images were acquired with ZEN software using Plan-Apochromat 10×/0.45 M27 and 20×/0.8 M27 objectives. Excitation wavelengths were 488 nm for DAF and Pxna-GFP and 561 nm for DAR and Alizarin Red S. Confocal images were acquired as z-stacks and are presented as single optical sections, maximum-intensity projections, or orthogonal sections, as indicated. Maximum-intensity projections and orthogonal sections were generated using Fiji/ImageJ. For Fig. 5, fluorescence intensity profiles were obtained from single optical sections using the Plot Profile command in Fiji. A 30-μm line was drawn across the fin ray, and the same line ROI was used to extract intensity profiles from the Pxna-GFP and DAR channels.

### Live imaging of actinotrichia and TRAP-positive cells

For live imaging of interactions between TRAP-positive cells and actinotrichia, *col9a1c* mutants carrying *Tg(TRAP:lifeact-GFP:ires:H2B-RFP)* at 1 mpf were labeled with DAR as described above. After DAR labeling, zebrafish were anesthetized with tricaine (MS-222), and the caudal fins were amputated near the base under anesthesia. The amputated fin explants were embedded in undiluted Matrigel (Corning, 356237) on 35 mm glass-bottom dishes (Iwaki, 3910-035). The Matrigel was allowed to polymerize at 37°C for 30 min. L-15 medium (Thermo Fisher Scientific, 21083-027) supplemented with 10% fetal bovine serum (Thermo Fisher Scientific, 16170-078) was then added to the dishes. Time-lapse imaging of interactions between actinotrichia and TRAP-positive cells was performed at 28 °C using an LSM 780 confocal microscope (Carl Zeiss) equipped with a Plan-Apochromat 20×/0.8 M27 objective. Z stacks spanning 33 μm at 1-μm intervals were acquired every 10 min with a frame size of 1024 × 1024 pixels. Lifeact-GFP fluorescence was used to visualize TRAP-positive cells. Because the emission spectra of DAR and H2B-RFP overlap, the red fluorescence channel may contain signals from both fluorophores; however, DAR fluorescence was predominant, and H2B-RFP fluorescence was not used for image interpretation or quantitative analysis.

### Quantification of TRAP reporter-positive cells

H2B-RFP-positive nuclei in wild-type, *col9a1c* mutant and *col9a1c; csf1ra* double mutant zebrafish carrying *Tg(TRAP:lifeact-GFP:ires:H2B-RFP)* at 1 mpf were quantified within a predefined distal region of the caudal fin using Fiji/ImageJ. The proximal boundary of the distal region was defined by connecting the proximal ends of the second bony segments counted from the fin tip in the fin rays within the analyzed region. The outline of the fin tissue within this boundary was determined from the Hoechst channel, and the resulting region of interest (ROI) was used for both area measurement and manual counting of RFP-positive nuclei. RFP-positive nuclei within the ROI were manually counted using the Cell Counter plugin, with each nucleus marked to avoid duplicate counting. The area of the same ROI was measured in Fiji/ImageJ, and the number of RFP-positive nuclei was normalized to the analyzed fin area and expressed as the number of RFP-positive nuclei per 100,000 µm². Five biological replicates were analyzed for each genotype.

### Quantification of actinotrichia-positive area

At 1 mpf, wild-type, *csf1ra* mutant, *col9a1c* mutant, and *col9a1c; csf1ra* double-mutant zebrafish were labeled with DAF and Alizarin Red S as described above. Actinotrichia-positive area was quantified in MIPs of caudal fin z-stacks using Fiji/ImageJ. The green (DAF) and red (Alizarin Red S) channels were separated. Because DAF labeled both actinotrichia and fin-ray bone, a correction factor (*k*) was calculated for each image from regions containing bone with little or no detectable actinotrichia. Within these regions, *k* was defined as the mean green fluorescence intensity divided by the mean red fluorescence intensity. The red-channel image was multiplied by *k* and subtracted from the green-channel image using the Image Calculator to generate a 32-bit floating-point image (corrected green = green –*k* × red). The distal fin region containing actinotrichia was selected for analysis. The lower threshold of the corrected green image was adjusted manually to include detectable actinotrichia while excluding background fluorescence. The thresholded image was then converted to a binary mask. Strong green signals in the gaps between adjacent fin-ray segments were excluded based on their location in the corresponding original image. The Wand tool was used to select the actinotrichia-positive region associated with each of the second, third, and fourth fin rays, counted from the dorsal side of the caudal fin. The area of each region was measured, and the three measurements were averaged to obtain a single value per fish. Four fish were analyzed per genotype.

### Bone staining and imaging of adult zebrafish fins

Before the experiments, the standard length (SL) of adult zebrafish was measured, and individuals with an SL of 2.1-2.3 cm were selected for subsequent analyses. Five individuals per genotype (wild-type, *csf1ra* mutant, *col9a1c* mutant, *col9a1c; csf1ra* double mutant) were labeled with Alizarin Red S as described above. After anesthesia with tricaine (MS-222), whole fish were mounted in a glass dish, and fluorescence images of the caudal fins were acquired using a BZ-X810 microscope (KEYENCE) with an RFP filter set. Proximodistal (PD) length was measured as the distance from the base of fin-rays to the distal tip of the longest fin ray. Dorsoventral (DV) length was measured as the distance between the distal tips of the longest fin rays in the dorsal and ventral regions of the caudal fin. Fin area was measured in Fiji/ImageJ by manually tracing the outline of the caudal fin. Fin-ray number was determined by manually counting the fin rays at the base of the caudal fin. The number of branch points along the fin rays was manually counted and recorded as the branching number. For fin-ray segment-length measurements, a reference position was defined at the level where the fin ray lateral to D1 or V1 terminated. Five consecutive segments of the third fin-ray counted from the dorsal side (D3) around this reference position were measured. The mean length of these five segments was used as the segment length for each individual.

### Statistical analysis

Statistical analyses were performed using GraphPad Prism 11. Data are presented as individual biological replicates with mean ± SD. For quantification of TRAP reporter-positive cells, statistical significance among genotypes was assessed using ordinary one-way ANOVA followed by Šídák’s multiple-comparisons test for the preselected comparisons of wild-type versus *col9a1c* mutant and *col9a1c* mutant versus *col9a1c; csf1ra* double mutant. Actinotrichia-positive area was analyzed using two-way ANOVA with *col9a1c* and *csf1ra* genotypes as factors, followed by Šídák’s multiple-comparisons test to compare *csf1ra* genotypes within each *col9a1c* genotype. Skeletal morphology parameters were analyzed using ordinary one-way ANOVA followed by Tukey’s multiple-comparisons test. P < 0.05 was considered statistically significant. The sample size (n) represents the number of individual zebrafish analyzed. Statistical significance is indicated as follows: *P<0.05, **P<0.01, ***P<0.001, and ****P<0.0001; ns, not significant.

## Acknowledgements

We thank Midori Tanaka and Rie Taniguchi of the Kondo Laboratory, Graduate School of Frontier Biosciences, Osaka University, for fish maintenance. We are grateful to Dr. Toshihiro Aramaki of the Kondo Laboratory for helpful discussions regarding zebrafish line generation and data interpretation. We also thank Dr. Ritsuko Suyama, Dr. Yasuhiro Hirano, Dr. Ryosuke Kaneko, and Dr. Ritsuko Morita for managing the confocal microscopes at the Graduate School of Frontier Biosciences, Osaka University. We acknowledge the Leica Imaging Lab at Osaka University for support in obtaining fluorescence imaging data.

## Competing interests

The authors declare no competing or financial interests.

## Author Contributions

Conceptualization, J.H. and J.K.; Investigation, J.H., H.H., H.N., and J. K.; Methodology, J.H. and J.K.; Writing – original draft, J.H. and J.K.; Project administration, J.K.; Supervision, J.K.; Visualization, J.H., J.K.; Writing – review & editing, J.H., H.H., H.N., S.K., and J.K.; Funding acquisition, J.H., S. K., and J.K.

## Funding

This research was funded by JSPS KAKENHI, Grant Number 20H05943, JSPS KAKENHI, Grant Number 21K06200, JSPS KAKENHI Grant Number JP25KJ1761, JST FOREST Program, Grant Number JPMJFR224P, and JST SPRING, grant number JPMJSP2138.

## Data and resource availability

All relevant data and details of resources can be found within the article and its supplementary information.

## Notes

### Competing Interest Statement

The authors have declared no competing interest.

